# Extracellular polymeric substances retain molybdenum in sulfate-reducing biofilms of *Desulfomicrobium escambiense* and a groundwater SRB enrichment culture

**DOI:** 10.64898/2026.12.16.774576

**Authors:** Morgan Rossier, Ann S. Ojeda, Rodney Tollerson

## Abstract

Removing molybdenum contamination from water resources is a complex challenge due to its high solubility. Water treatment utilizing sulfate-reducing bacteria (SRB) has been proposed as a promising strategy for metal bioremediation, yet the influence of biofilm growth on molybdenum sequestration and microbial responses remains poorly understood. In this study, we investigated the effects of molybdenum exposure on biofilm formation and gene expression in a molybdenum-sequestering enrichment culture derived from coal combustion product (CCP)-impacted groundwater, and a pure culture of *Desulfomicrobium escambiense*, a dominant member of the groundwater enrichment culture. Growth was unaffected up to 0.1 mM molybdate, but higher concentrations reduced the apparent growth of both cultures. Molybdate also reduced biofilm biomass in both cultures at 0.1 mM, and in the monoculture of *D. escambiense* at the environmentally relevant concentration of 1.564 µM. RNA sequencing revealed that growth mode (planktonic vs. biofilm-association) was the primary driver of transcriptional variation, with 131 differentially expressed genes. More genes were significant in molybdate response in biofilms than in planktonic cells, including differential expression of genes associated with cyclic di-GMP signaling, quorum sensing, metal sensing, and molybdenum metabolism. Despite reduced biofilm biomass under molybdenum stress, molybdate exposure increased molybdenum most in the biofilm-associated fraction of the enrichment community. In *D. escambiense*, the biofilm-associated fraction showed the largest increase in molybdenum accumulation when compared with planktonic cells. These findings suggest that extracellular polymeric substances may be sites of molybdenum accumulation and that biofilms exhibit distinct transcriptional responses to molybdenum exposure, highlighting their potential importance in SRB-mediated molybdenum bioremediation.

**Importance:** Molybdenum contamination is an emerging environmental concern, but microbial mechanisms that influence its mobilization and sequestration remain poorly understood. We show that extracellular polymeric substances from the sulfate-reducing bacterium *Desulfomicrobium escambiense* and a groundwater enrichment culture retain molybdenum. In the enrichment culture, the increase in retained molybdenum following molybdate exposure differed among culture fractions and was largest in the biofilm-associated fraction, despite reduced biofilm biomass under high molybdenum stress. Transcriptomic analyses revealed biofilm-specific responses involving signaling, metal sensing, and stress-response pathways. These findings suggest that biofilm-associated processes may play a key role in molybdenum sequestration and provide new insights into the physiology of sulfate-reducing bacteria relevant to bioremediation of metal-contaminated environments.

## Introduction

Molybdenum is an essential trace element required by many organisms, where it functions as a cofactor in enzymes that catalyze redox reactions; however, at elevated concentrations it has been shown to inhibit microbial growth and pose human health risks (Thorgersen et al. 2015; ATSDR 2020). Molybdenum commonly exists as a highly soluble molybdate ion in environmental systems, and its mobility in groundwater complicates remediation. Traditional metal remediation strategies, including chemical precipitation, adsorption, and ion exchange can remove molybdenum, but the effectiveness depends on treatment conditions and cost is a limiting factor (Gustafsson 2003; Goldberg et al. 1996). As sites with elevated molybdenum concentrations continue to be identified, there is a growing need to understand potential alternative mechanisms for remediation (Harkness et al. 2017; Pichler et al. 2017).

Microbial bioremediation offers a more sustainable and cost-effective alternative to conventional remediation technologies (Tayang and Songachan 2021). Sulfate-reducing bacteria (SRB) are of particular interest because of their ability to transform dissolved metals into less mobile forms as metal sulfides (Hu et al. 2024). During dissimilatory sulfate reduction, SRB use sulfate as a terminal electron acceptor, producing sulfide that then interacts with dissolved metal ions to form insoluble metal sulfide precipitates, reducing metal mobility and bioavailability (Gadd and White 1993). SRB have also demonstrated ability to influence metal fate through enzymatic reduction into less soluble oxidation states as well as adsorption to cell surfaces and extracellular polymeric substances (EPS). EPS can contain functional groups capable of binding metal cations, promoting mineral nucleation (Xu and Chen 2020). As the primary structural component of microbial biofilms, EPS forms a matrix of polysaccharides, proteins, nucleic acids, and lipids that surround microbial cells (Hall-Stoodley et al. 2004). Biofilm growth substantially alters microbial physiology relative to planktonic growth through changes in gene expression, metabolism, and stress tolerance (Resch et al. 2005; Booth et al. 2011). Although biofilms have been shown to enhance metal sequestration through direct metal binding and an increased tolerance to environmental stress (Jasu and Ray 2021), the transcriptional changes underlying these biofilm-associated processes are not known in SRB in response to metal exposure. Identifying genes associated with biofilm formation and metal tolerance may help identify the molecular mechanisms behind molybdenum sequestration.

Our group recently enriched and described a sulfate-reducing microbial community from groundwater impacted by a molybdenum plume associated with a coal combustion product site (Malina et al. 2025). Under laboratory conditions, this enrichment reduced dissolved molybdenum concentrations from 3 ppm to below detection levels (< 0.01 ppb) within approximately 150 hours. *Desulfomicrobium escambiense* was identified as the dominant member of the community and was most transcriptionally active during molybdenum amendment. Although *D. escambiense* has been reported in environmental and engineered systems (Genthner et al. 1997; Zhou et al. 2025; Feng et al. 2022), little is known about its physiological responses to environmental stress. Research on its response to elevated molybdenum concentrations has been limited to observations of growth suppression (Wang et al. 2024), and no studies have examined its capacity for biofilm formation or the potential role of biofilms in bioremediation. Given its dominance within the molybdenum-sequestering enrichment, study of *D. escambiense* in isolation provides an opportunity to understand the physiological and transcriptional responses of an SRB to molybdenum exposure and biofilm growth which may inform the development and optimization of SRB-based strategies for molybdenum bioremediation.

The objectives of this study were to characterize the effects of molybdenum exposure on the growth and biofilm formation of *D. escambiense* and the sulfate-reducing enrichment culture, identify transcriptional responses associated with biofilm growth and molybdenum exposure using RNA sequencing, and determine the distribution of sequestered molybdenum between biofilm and planktonic biomass. We hypothesized that molybdenum exposure would alter biofilm formation and gene expression, and that biofilm associated biomass would retain a larger portion of molybdenum than planktonic cells, supporting a role for SRB biofilms in molybdenum bioremediation.

## Methods

### Organisms and growth conditions

*Desulfomicrobium escambiense* (DSM 10707) was obtained from DSMZ and grown in DSMZ 63 (Postgate C) media under anaerobic conditions. The enrichment culture was originally collected from groundwater contaminated with molybdenum at a CCR impoundment site (EPRI 01157). The groundwater was previously enriched for sulfate reducing bacteria using modified Barr’s media (Malina et al. 2025). Sodium molybdate was used as a molybdenum source.

### Growth curves

Growth curves were performed to determine the effect of molybdenum on the growth of *D. escambiense* and the enrichment culture. Overnight cultures were diluted into fresh Postgate C medium amended with a gradient of sodium molybdate concentrations. Cultures were grown anaerobically at 30°C in 15 mL serum tubes, without shaking. Optical density (OD_600_) was measured at regular time intervals. Prior to each measurement, cultures were gently mixed to homogenize the tubes.

### Crystal Violet Microtiter Biofilm Assay

We determined biofilm formation using a crystal violet assay, as previously described (Allkja et al. 2021; Filloux and Ramos 2014). To generate a standard curve, 0.001% crystal violet was serially diluted across a 96 well plate, and absorbance was measured at 540 nm. Optical density values corresponding to known concentrations of crystal violet were plotted, and a linear regression analysis was performed. The resulting equation was used to convert absorbance measurements into crystal violet concentrations (Fig. S1).

Overnight cultures of *D. escambiense* and the enrichment culture were diluted to an OD_600_ of ∼0.01. 50 µL of the diluted culture was cultured in a 96-well polystyrene plate containing 150 µL of Postgate C medium (Postgate 1963) amended with sodium molybdate to achieve final concentrations of 0 mM, 1.564 µM and 0.1 mM. Concentrations were chosen based on environmental relevance (1.564 µM) or based on growth observed in the growth curves. Plates were incubated anaerobically at ambient temperature for 3 days in a Coy anaerobic chamber. Following incubation, plates were taken out of the anaerobic chamber, planktonic cells were removed by pipetting, and the wells were rinsed with 1× PBS. Adherent biofilms were stained with 0.001% crystal violet; excess stain was removed by rinsing with deionized water. Plates were dried completely before bound crystal violet was solubilized with 95% ethanol. Absorbance was measured at 540 nm on a 96-well plate spectrophotometer. Each plate was inoculated from an independent culture, with three plates per culture type. Biofilm biomass was analyzed using a linear mixed model in R (4.5.2) with the lmerTest package (Kuznetsova et al. 2017), with molybdate concentration, culture type, and their interaction as fixed effects and plate as a random effect. Pairwise comparisons used estimated marginal means with Holm-adjusted P values (emmeans 2.0.5; Lenth 2026).

### RNA-seq sampling and differential expression analysis

*Desulfomicrobium escambiense* cultures were inoculated from overnight cultures into Postgate C medium containing either 0 or 0.1 mM sodium molybdate. Cultures were grown in 50 mL volumes in 134 mL serum vials at 30°C for 7 days. Three independent biological replicate cultures were prepared for each molybdate treatment.

Following incubation, planktonic and biofilm-associated cells were collected separately from each serum vial. Planktonic cells were harvested by centrifugation at 12,000 × g for 2 min. Biofilm-associated cells were collected from the walls of the serum vials using sterile, RNase-free cell scrapers. The planktonic and biofilm-associated samples collected from each vial represented paired fractions from the same biological replicate.

Total RNA was extracted from both fractions using TRIzol reagent according to the manufacturer’s instructions (Invitrogen). Ribosomal RNA was depleted using the pan-bacterial riboPOOL rRNA depletion kit (siTOOLs Biotech). Strand-specific RNA-seq libraries were prepared using the NEBNext Ultra II Directional RNA Library Prep Kit for Illumina (New England Biolabs). Twelve libraries were indexed, pooled, and sequenced by SeqCenter (Pittsburgh, Pennsylvania, USA) on an Illumina NextSeq 2000 using 100 bp single-end sequencing.

Raw sequencing reads were assessed for quality using FastQC (0.12.1). One biofilm library from the 0 mM treatment returned essentially no sequence, and three further libraries (one planktonic 0 mM replicate and one each of the biofilm and planktonic 0.1 mM replicates) were excluded because read quality fell below Q30. Differential expression was therefore based on eight libraries, two biological replicates per growth mode and treatment. Adapter sequences and low-quality bases were removed using Cutadapt (5.2). Trimmed reads were aligned to the D. escambiense reference genome assembly ASM42882v1 (RefSeq accession GCF_000428825.1) using Bowtie2 (2.5.5). Gene-level read counts were generated from the resulting alignments using featureCounts (2.1.1) and the corresponding RefSeq genome annotation. Sequence data for all twelve libraries are available under BioProject PRJNA1579088.

Differential-expression analysis was performed in R (4.5.2) using DESeq2 (1.50.2; Love et al. 2014). Before fitting, genes with total counts of 10 or fewer were removed in all models except the interaction Wald model. The analysis evaluated the effects of growth mode (biofilm-associated versus planktonic), molybdate treatment (0 versus 0.1 mM sodium molybdate), and their interaction. Genes were considered differentially expressed when the Benjamini–Hochberg-adjusted *P*-value was ≤ 0.05 and the |log_2_FC| ≥ 1.

### Colorimetric determination of molybdenum concentration

Molybdenum standards were prepared by serially diluting 0.125 mM concentration of sodium molybdate (VWR, ≥ 99.5%) across a 96 well plate. Then, 50 µL of 2.5× nitric acid digestion mix was added to each standard. 160 µL of either quercetin mix or ethanol mix were added to each standard, and absorbance was measured at 419 nm. The standard absorbance values were plotted against known sodium molybdate concentrations to produce a standard curve, and linear regression analysis was used to derive an equation for calculating molybdenum concentration from absorbance values (Fig. S2).

Molybdenum concentrations in biofilm, planktonic, and supernatant fractions were determined using an adapted colorimetric method previously described for protein samples (Donaghy et al. 2025). *D. escambiense* and enrichment cultures were grown in Postgate C medium without molybdenum as the control or with 0.1 mM sodium molybdate and incubated for 7 days at 30°C. Cultures were centrifuged for 5 minutes at 10,000 × *g* at 4°C to separate planktonic cells from the supernatant fraction. Supernatants were filtered using 0.22 µm syringe filters. Cell pellets were washed and resuspended with sterile nanopure water. The whole biofilm-associated fraction was collected by scraping biomass from the serum vials and resuspending the material in sterile nanopure water. Both planktonic and biofilm-associated samples were resuspended in equal volume.

Biofilm and planktonic fractions were lysed by probe sonication at 50% amplitude for 5 minutes (30 seconds on, 30 seconds off). 2.5× Nitric acid digestion mix was added to each sample (biofilm, planktonic and supernatant) to a final concentration of 250 mM nitric acid and 0.0025% sodium fluoride. All samples were incubated at 65°C overnight with intermittent vortexing. Following digestion, samples were centrifuged at 20,000 × *g* for 20 minutes and 200 µL of the supernatant was transferred to a 96-well plate. Either 160 µL of ethanol blank mix (used to subtract background absorbance) or quercetin reagent mix was added to each sample, and absorbance was measured at 419 nm using a 96-well plate spectrophotometer. Molybdenum concentrations were calculated from the linear standard curve (R^2^=0.9989, Fig. S2). Standards and samples each received 50 µL of digestion mix per 200 µL; standard concentrations, including the 0.125 mM top standard, are expressed after acid addition. Because the assay response is enhanced in the presence of extracellular polymeric substances (see EPS-Mo binding experiments), concentrations in biofilm and planktonic fractions are reported as apparent concentrations and were compared only between treatments within a fraction. Samples were internally controlled due to both planktonic and biofilm biomass originating from the same culture. Fold increases were calculated from the averages of biological replicates. Differences in molybdenum concentration were analyzed separately for *D. escambiense* and the enrichment culture using linear mixed-effects models fitted by restricted maximum likelihood in R (4.5.2) with the nlme package (Pinheiro and Bates 2000). Treatment, fraction, and their interaction were fixed effects, and biological replicate (culture bottle) was a random effect. Residual variance increased with fitted concentration, so a power-of-the-fitted-value variance function was included. The estimated power was 3.00 for *D. escambiense* and 1.63 for the enrichment culture. Fixed effects were tested with marginal F-tests using containment degrees of freedom. Planned treatment comparisons within each fraction, and contrasts comparing the treatment effect between fractions, were obtained with emmeans (2.0.5; Lenth 2026) and Holm-adjusted. Significance was set at *P* ≤ 0.05.

### EPS extraction

Extracellular polymeric substances were extracted from *D. escambiense* monocultures and enrichment cultures following a protocol optimized for *D. vulgaris* (Han et al. 2026). 500 mL of both culture types were grown to early stationary phase (OD_600_ ∼2.0) in Postgate C media as biological replicates. Cells were harvested by spinning at 12,500 × *g* for 3 minutes, and washed three times with sterile 1× PBS. Pellets were resuspended in sterile 0.05% NaCl and placed in a 45°C water bath for 30 minutes. Cells were pelleted again for 3 minutes at 8,000 × *g*, and the supernatant filtered through a 0.22 µm filter. Filtered supernatant was dialyzed for 48 hours in a 3.5 kDa dialysis membrane, with stirring at 4°C, with frequent buffer exchanges. Post dialysis, samples were lyophilized for 24 hours (-50°C, 0.133 mbar).

### EPS-Mo binding experiments

Lyophilized EPS products from each 500 mL culture were resuspended in 1.6 mL DI H_2_O (pH 7), 500 µL aliquots were taken to make up 3 sample types. EPS showed a linear relationship with concentration and absorbance in the absence of molybdenum (Fig. S3). To account for this, each replicate was divided into a blank, control and treatment, each containing 500 µL of resuspended EPS and either 500 µL DI H_2_O (Blank and control) or 500 µL 0.1 mM sodium molybdate to reach a final concentration of 0.05 mM molybdenum. Samples were incubated for 24 h at RT with gentle rotating. After incubation, samples were filtered through a 100 kDa centrifugal filter, and washed four times with H_2_O. A molybdate-only control without EPS was carried through the same filtration and washing. No retentate remained after washing, indicating that molybdate alone is not retained by the filter under these conditions. The retentate volume after washing was approximately 90 µL. Post washing, 40 µL of retentate was placed in a 96 well plate, and the colorimetric determination of molybdenum was performed as described previously. Blank sample absorbance was subtracted from all corresponding replicate controls and treatments, and absorbance was transformed using the linear standard curve (R^2^=0.9989, Fig. S2). Assay response was also characterized against a constant EPS background using known molybdate concentrations from 0 to 0.075 mM (Fig. S4). The response remained linear (R² = 0.9908), but the slope was approximately 1.5-fold greater than that of the molybdate-only standard curve (3.14 versus 2.06 absorbance units per mM), indicating a positive matrix effect of EPS on the quercetin–molybdate reaction. Because control and molybdate-treated samples carried equivalent EPS backgrounds, this proportional effect cancels in within-fraction comparisons; absolute values are therefore reported as apparent molybdenum concentrations and are not compared between fractions. Molybdate-treated EPS retentates produced absorbance values above the highest molybdate standard (0.125 mM) and above the 0.075 mM upper limit of the EPS-background linearity check, so their concentrations are extrapolated from the linear standard curve. They are reported as apparent concentrations and are used only for comparison between treatments within a culture type. The four washes were sufficient to remove unbound, soluble molybdate from the retentate (Fig. S5). Four independent EPS extractions were performed per culture type, with each extraction split between the control and molybdenum treatment (n=4). Differences in molybdenum concentration were analyzed separately for both culture types using a linear mixed model in R (4.5.2) using the lmerTest package (Kuznetsova et al. 2017). Treatment (0 Mo and 0.05 mM Mo) and culture types were fixed effects, and biological replicate was a random effect.

## Results

### Concentration-dependent growth responses of *Desulfomicrobium escambiense* and enrichment community to molybdate

To better understand the potential role of *D. escambiense* in molybdenum bioremediation, we first determined how molybdenum concentrations impacted the monoculture and *D. escambiense-*containing enrichment culture using growth analysis in increasing concentrations of molybdate. Molybdate altered the apparent growth of *D. escambiense* and the enrichment culture in a concentration-dependent manner (Figure 1). In *D. escambiense*, cultures grown with 0, 1.564 µM, or 0.1 mM molybdate reached substantially higher OD_600_ values than cultures exposed to concentrations of 0.2 mM or greater. The 0.1 mM condition reached the highest mean OD_600_ in the monoculture. Concentrations of 0.2 mM or greater strongly suppressed growth.

**Figure 1.**
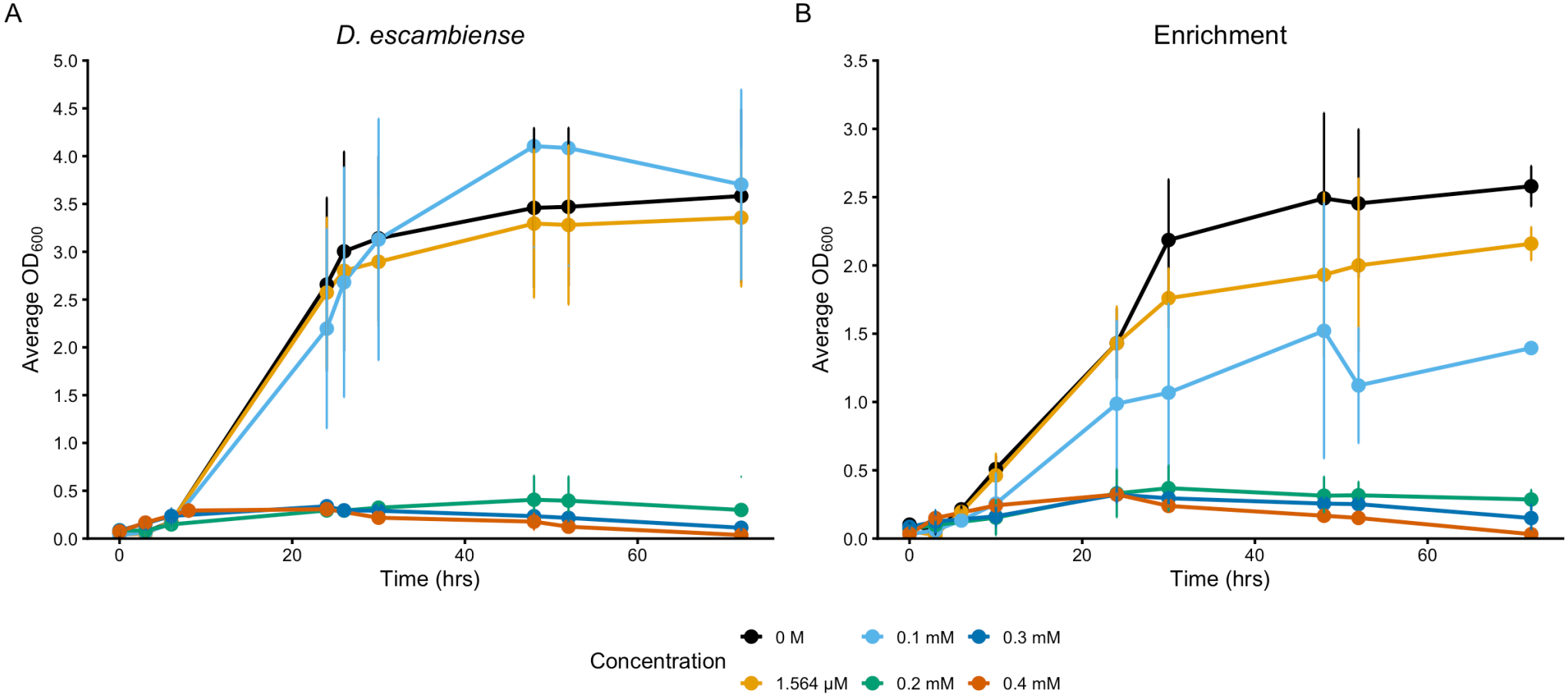
Effect of molybdate on the growth of (A) *Desulfomicrobium escambiense* and (B) the enrichment community. Growth curves of (A) *D. escambiense* and (B) the enrichment community grown in Postgate C medium amended with increasing concentrations of sodium molybdate. Growth was monitored by measuring optical density at 600 nm (OD_600_) over time. Each growth curve was performed in biological triplicate.

The enrichment community showed a similar concentration-dependent response. Cultures grown without added molybdate reached the highest final OD_600_, followed by cultures grown with 1.564 µM and 0.1 mM molybdate. Concentrations of 0.2 mM molybdate or greater strongly suppressed growth, like the monoculture. These results indicate that both monoculture and enrichment cultures tolerated molybdate concentrations up to 0.1 mM but showed substantially reduced growth at concentrations of 0.2 mM or greater.

### Molybdate exposure decreases biofilm biomass in *Desulfomicrobium escambiense* and the enrichment community culture

To determine the impact of molybdenum on biofilm formation, we used a crystal violet (CV) assay to quantify biofilm formation in a 96-well plate. We compared OD_540_ against CV concentration, and linear regression analysis was performed resulting in the slope used to calculate crystal violet concentration (y = 44.832x + 0.024, R^2^ = 0.9992; Fig. S1). Molybdate concentration significantly affected biofilm biomass (linear mixed-effects model, F_2,8_ = 42.95, *P* = 5.3 × 10⁵), whereas culture type (F_1,4_ = 4.90, P = 0.091) and the culture × molybdate interaction (F_2,8_ = 1.63, P = 0.25) did not (Table S1). Both *D. escambiense* and the enrichment cultures produced significantly greater biofilm biomass than the uninoculated control group across all molybdate treatments (Holm-adjusted pairwise comparisons, *P* < 0.001; Table S1). No significant differences in biofilm biomass were observed between *D. escambiense* and the enrichment community within each treatment level. Both culture types showed decreased biofilm biomass with 0.1 mM sodium molybdate addition. Under 1.564 µM molybdate conditions, *D. escambiense* had a significant reduction in biofilm biomass relative to the 0 mM control (mean difference = 0.00292 g/L CV, *t* = 3.08, Holm-adjusted *P* = 0.0152), corresponding to a ∼15.7% decrease in biofilm. Only *D. escambiense* monoculture showed a significant reduction at 1.564 µM, although the responses of the two cultures did not differ statistically (culture × molybdate interaction, *P* = 0.25). Both culture types had a significant reduction in biofilm biomass compared to the control at 0.1 mM, with *D. escambiense* experiencing a 34.7% decrease (Holm-adjusted *P* = 4.2 × 10^−4^) and the enrichment culture’s biomass decreased by 36.1% (Holm-adjusted *P* = 0.001).

**Figure 2.**
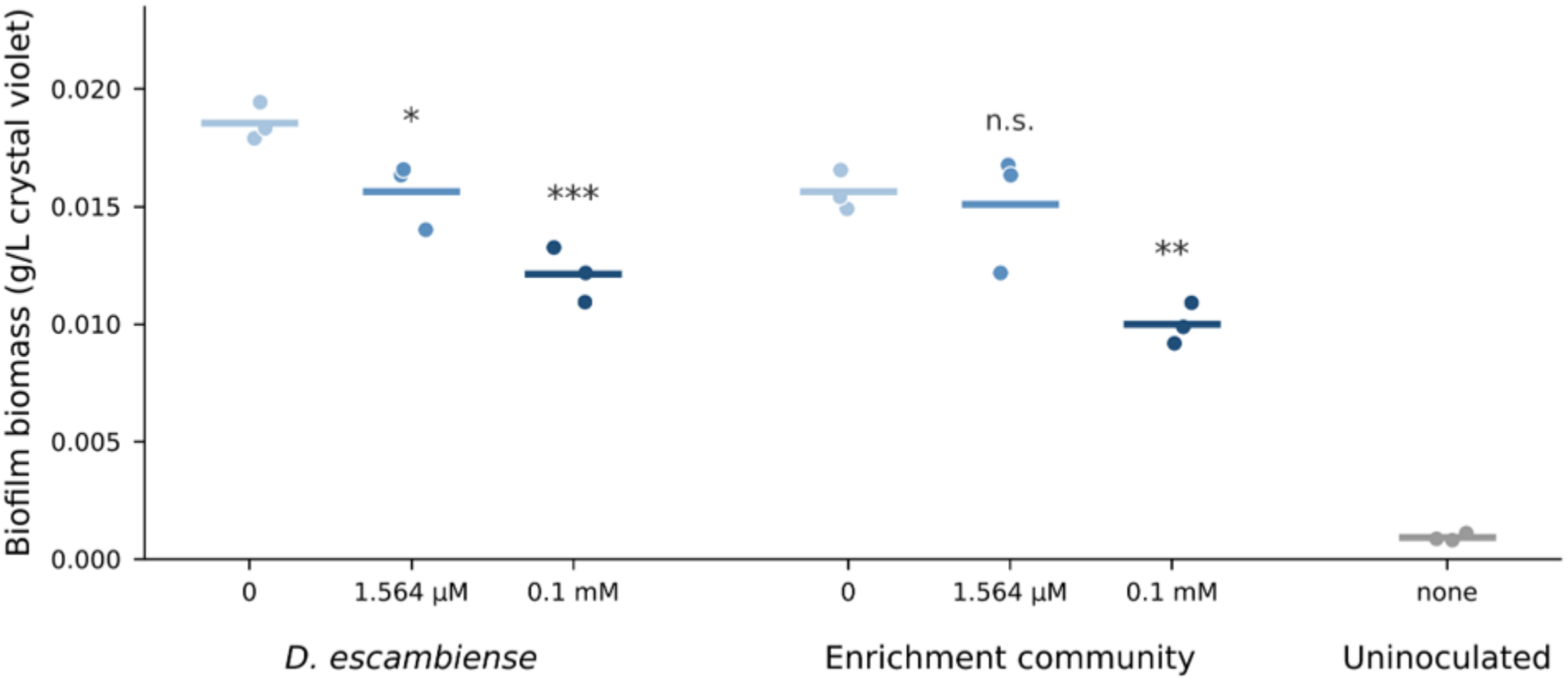
Biofilm biomass of *Desulfomicrobium escambiense* and the enrichment community under varying concentrations of molybdate. Each point is the mean of 12 technical wells from one independent culture (n = 3 per group); horizontal bars are group means. Biomass was determined from the crystal violet standard curve (Fig. S1). Differences were tested with a linear mixed-effects model with biological replicate as a random effect, Type III ANOVA with Satterthwaite degrees of freedom, and pairwise comparisons on estimated marginal means with Holm adjustment. Asterisks denote comparisons against the 0 mM control within the same culture: *, *P* ≤ 0.05; **, *P* ≤ 0.01; ***, *P* ≤ 0.001. The 0.1 mM and 1.564 µM groups also differed from each other in both cultures (*P* = 0.0119 and *P* = 0.00133). All inoculated groups exceeded the uninoculated control (*P* ≤ 1.1 × 10⁻⁶). Full statistics are in Table S1.

### Growth mode and molybdate exposure alter the transcriptome of *D. escambiense*

We performed RNA sequencing to determine if exposure to high concentrations of molybdate led to distinct transcriptional responses in biofilm and planktonic cells and to identify genes potentially involved in biofilm formation and molybdenum sequestration. Differential expression analysis showed significant transcriptional differences between biofilm and planktonic growth in *D. escambiense*. Independent of molybdate conditions, 131 genes were differentially expressed between biofilm and planktonic fractions (*P*_adj_ ≤ 0.05, |log_2_FC| ≥ 1), with 104 genes showing significantly higher expression in biofilms and 27 genes showing significantly higher expression in planktonic fractions (Dataset S1A). We then compared the 0 Mo control groups to identify genes specifically associated with biofilm development and found 20 genes with significantly higher expression in biofilm cells; none were higher in planktonic cells (*P*_adj_ ≤ 0.05, |log_2_FC| ≥ 1) (Dataset S1B). These results indicate that growth mode is a major factor determining transcriptional gene expression in *D. escambiense*. This separation was maintained under molybdate exposure, with 148 genes differentially expressed between biofilm and planktonic fractions in molybdate-amended cultures (Dataset S1C).

Molybdate amendment also influenced the transcriptome across both growth modes, with 19 genes being differentially expressed between treatments (Dataset S1D). Increased expression in response to 0.1 mM molybdate was observed in 16 genes, and 3 genes showed higher expression in 0 mM molybdate control groups.

To further explore the difference in molybdate responses within each physiological state, biofilm and planktonic fractions were compared individually. In biofilms, molybdate amendment resulted in the differential expression of 35 genes, with 28 of these genes showing higher expression in 0.1 mM molybdate and 7 genes with increased expression in 0 mM molybdate (Dataset S1E). In the planktonic fraction, 6 genes were differentially expressed, with 3 genes showing higher expression in each condition (Dataset S1F). The growth mode × molybdate interaction term identified no individually significant genes (Dataset S1G), indicating that the difference in the number of responsive genes between fractions was not statistically supported at the level of individual genes. Nonetheless, more genes met the significance thresholds in biofilm-associated cells than in planktonic cells under molybdate exposure.

Clustering of the 74 genes significantly differentially expressed (*P*_adj_ ≤ 0.01) in response to growth mode and/or molybdate amendment revealed distinct expression patterns associated with both factors (Figure 3C). Samples clustered mostly according to growth mode (biofilm vs planktonic). Genes clustered into several major groups. The largest cluster of 57 genes showed greater expression in biofilm samples and lower expression in planktonic samples. A cluster of 3 genes exhibited the opposite pattern, with higher expression in only the planktonic samples. A cluster of 13 genes showed highest expression in molybdate-amended biofilms.

**Figure 3.**
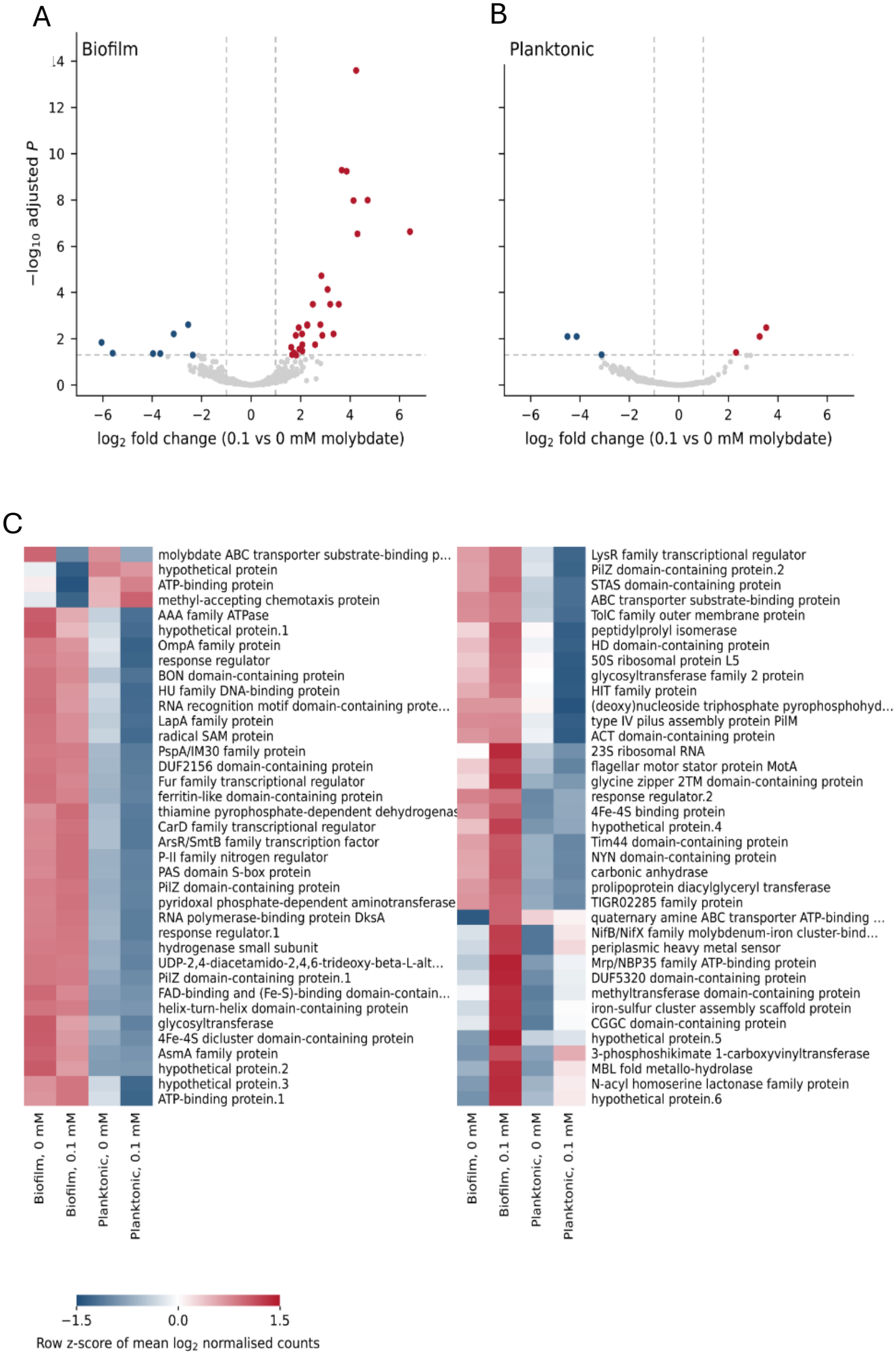
Significantly differentially expressed genes in *Desulfomicrobium escambiense* across biofilm and planktonic growth under 0 and 0.1 mM molybdate. Volcano plot comparing gene expression changes with 0.1 mM molybdenum amendment in (A) biofilm and (B) planktonic monocultures of *D. escambiense*. Positive log_2_FC indicates higher expression under molybdate exposure. Significance was determined by |log_2_FC| ≥ 1 and *P*_adj_ ≤ 0.05. (C) Genes shown are those differentially expressed at *P*_adj_ ≤ 0.01 in the growth-mode or molybdate main effect of the multifactor model (n = 74).

### Molybdate response differs among culture fractions, with the largest increase in the biofilm-associated fraction

To determine whether molybdate exposure increases molybdenum in the biofilm-associated fraction, we compared molybdenum concentrations between control and molybdate-treated cultures within the biofilm, planktonic, and supernatant fractions of *D. escambiense* and the enrichment community. We collected biofilm-associated and planktonic fractions from the same culture and resuspended to equal volumes to compare across treatments within a fraction.

**Figure 4.**
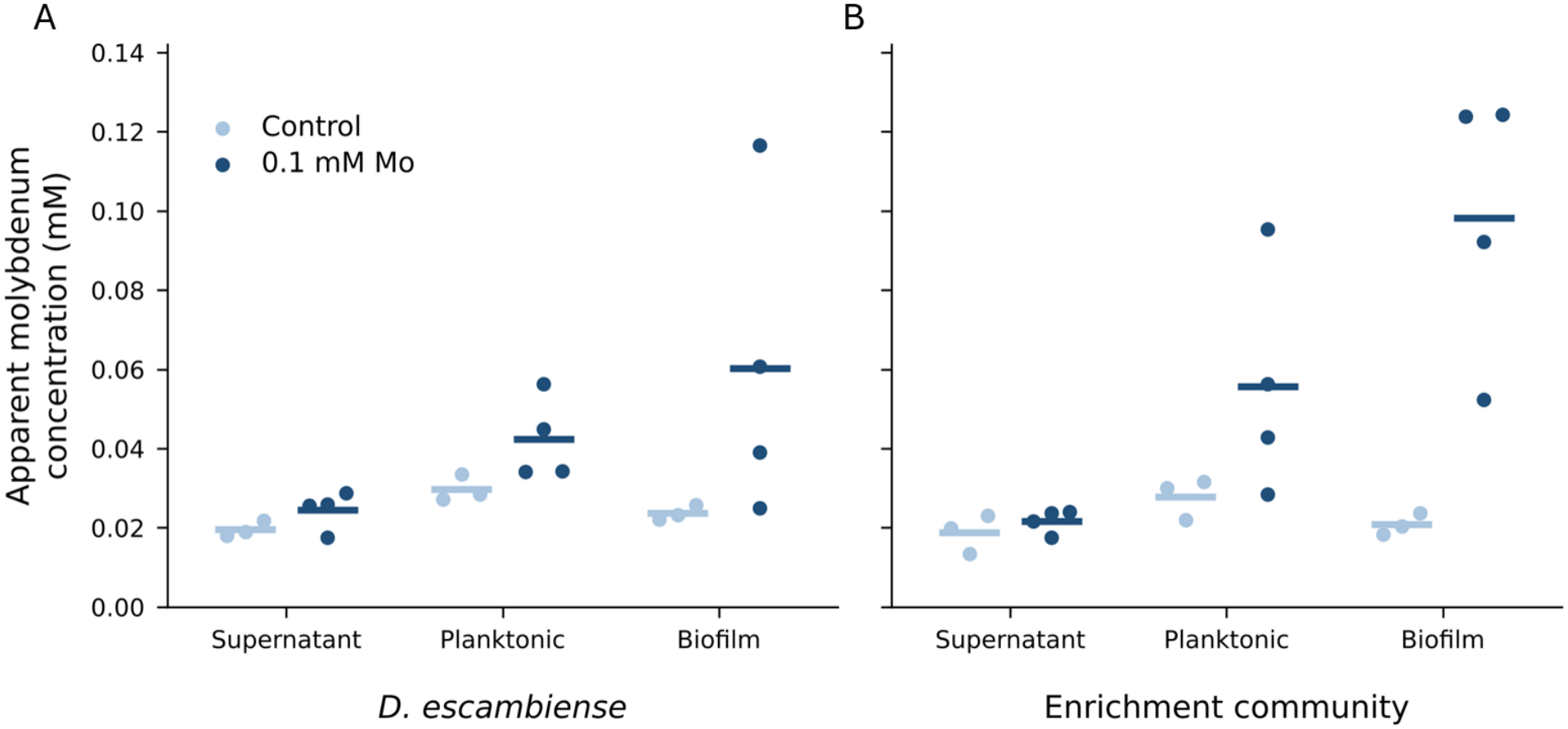
Molybdenum concentrations in biofilm, planktonic and supernatant fractions of monoculture and enrichment. Molybdate exposure raises apparent molybdenum in the biofilm-associated fraction of the enrichment community. Each point is one culture bottle (n = 3 control, n = 4 molybdate-treated per culture type). Horizontal bars are group means. Values are apparent concentrations read from the molybdate standard curve (Fig. S2). Concentrations are compared between treatments within a fraction and not between fractions. Data were analyzed separately for each culture type with linear mixed-effects models fitted by REML with biological replicate as a random effect and a power-of-the-fitted-value variance function, with containment degrees of freedom. The treatment × fraction interaction was significant in the enrichment community (F₂,₁₀ = 6.49, P = 0.016) but not in D. escambiense (F₂,₁₀ = 2.44, *P* = 0.138); the treatment effect was larger in the biofilm-associated fraction than in the supernatant in the enrichment community (difference of differences = 0.0744 mM, Holm-adjusted *P* = 0.048). No fraction-specific treatment comparison reached significance after Holm correction (Tables S2 to S5).

In both *D. escambiense* monoculture and the enrichment community, biofilm-associated material showed the largest increase in recovered molybdenum following molybdate exposure, although no fraction-level treatment comparison was significant in either culture after Holm correction. The corresponding changes in planktonic cells and supernatants were not significant in either culture. The enrichment community provided additional evidence that the magnitude of the molybdate response differed among fractions. A fraction-dependent response is therefore supported in the enrichment community by the treatment × fraction interaction. In *D. escambiense* monoculture, the pattern is similar in direction, but neither the treatment effect nor the interaction was significant.

In *D. escambiense,* the biofilm-associated fraction showed the largest estimated response to molybdate exposure. Its estimated marginal mean molybdenum concentration increased from 0.0241 mM in the unamended control to 0.0551 mM following molybdate treatment, corresponding to a 2.29-fold increase (Table S3). The largest treatment-associated increase was observed in the biofilm-associated fraction (estimated difference = 0.0310 mM, Holm-adjusted *P =* 0.2488), followed by the planktonic-cell fraction (estimated difference = 0.0119 mM, Holm-adjusted *P* = 0.3027) and the supernatant fraction (estimated difference = 0.0042 mM, Holm-adjusted *P* = 0.3027). Although none of the fraction-specific treatment comparisons were statistically significant following correction, the larger estimated increase in the biofilm-associated fraction is consistent with a potential contribution of biofilm-associated material to molybdenum accumulation in *D. escambiense.* Neither the overall effect of molybdate treatment (F_1,5_ = 1.99, P = 0.217) nor the treatment × fraction interaction (F_2,10_ = 2.44, P = 0.138) was significant (Table S2).

In the enrichment community, the effect of molybdate exposure depended on culture fraction (treatment × fraction interaction, F_2,10_ = 6.49, P = 0.016; Table S2). The estimated marginal mean molybdenum concentration in the biofilm-associated fraction rose from 0.0208 mM in the unamended control to 0.0982 mM following molybdate treatment, a 4.71-fold increase, against smaller changes in the planktonic-cell (0.0279 to 0.0557 mM) and supernatant fractions (0.0188 to 0.0217 mM). The treatment effect was larger in the biofilm-associated fraction than in the supernatant (difference of differences = 0.0744 mM, Holm-adjusted *P* = 0.048; Table S5), whereas the biofilm and planktonic fractions did not differ in this respect (*P* = 0.104). Taken individually, none of the fraction-specific treatment comparisons reached significance after correction (biofilm 0.0774 mM, *P* = 0.088; planktonic 0.0278 mM, *P* = 0.098; supernatant 0.0029 mM, P = 0.364), and neither did the overall effect of treatment (F_1,5_ = 0.99, *P* = 0.364). The interaction therefore provides the statistical support for a fraction-dependent response, with the biofilm-associated fraction showing the largest estimated increase.

### Extracted EPS retains molybdenum

To assess if extracellular polymeric substances are contributing to molybdenum retention, cell-free EPS extracts were tested to determine potential EPS associated binding and retention. Molybdate-treated EPS fractions exhibited significantly higher molybdenum concentrations than the untreated controls (F_1,6_=143.26, *P* = 2.0 × 10^-5^). Pairwise comparisons show significant increases in molybdenum concentrations for both *D. escambiense* (*P* = 2.3 × 10^-4^) and the enrichment culture (*P* = 2.0 × 10^-4^). Neither culture type (*F*_1,6_= 0.73, *P* = 0.42) nor the interaction between culture type and treatment (*F*_1,6_ = 0.77, *P* = 0.41) was significant, indicating that treatment-associated increase in molybdenum concentration did not significantly differ between culture types.

**Figure 5.**
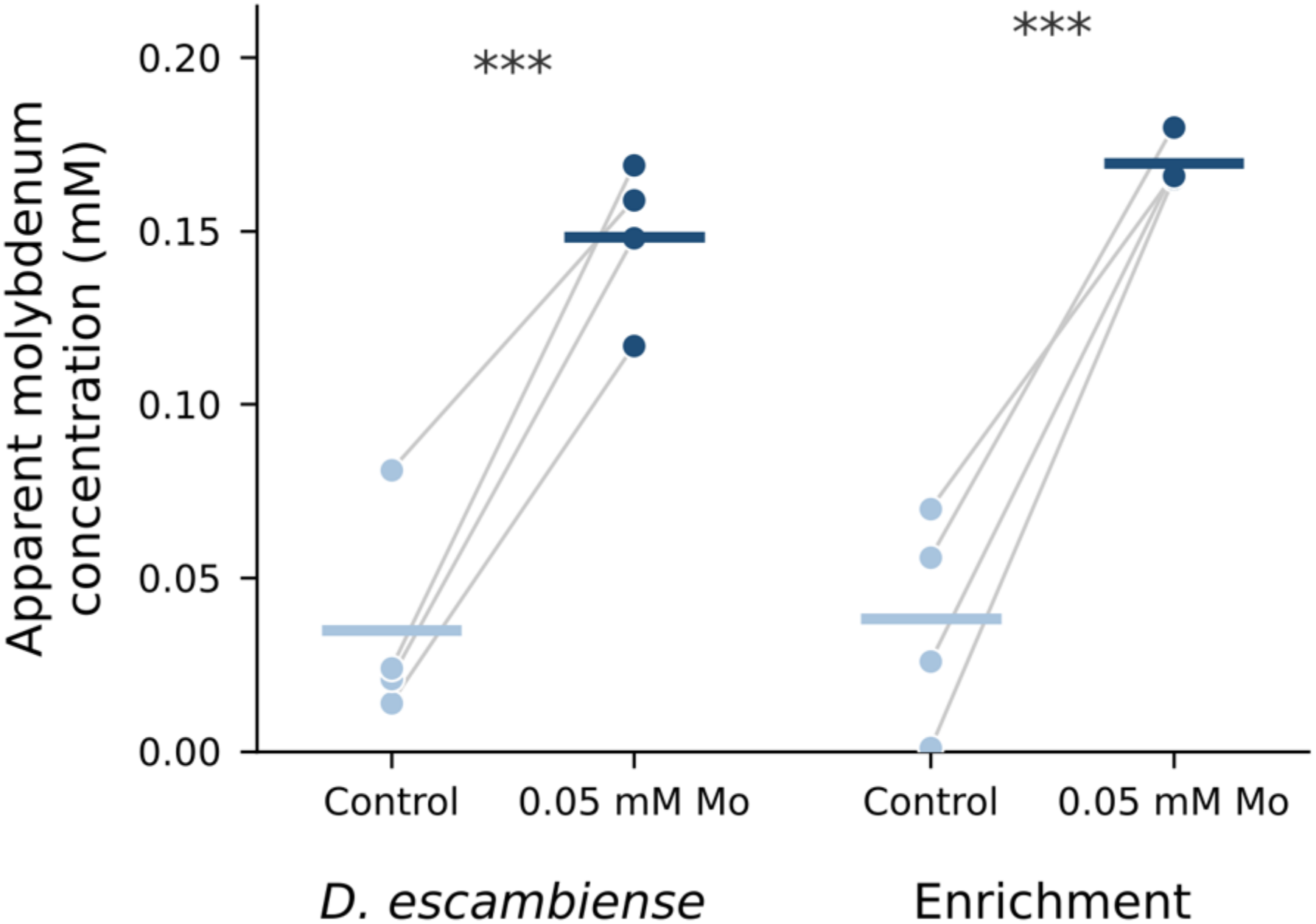
Molybdenum concentrations in extracted EPS of monoculture and enrichment. EPS extracted from each culture was incubated with or without 0.05 mM sodium molybdate; control and treated aliquots came from the same extraction and were resuspended to the same volume. Each point is one independent EPS extraction (n = 4 per culture), and the line joins the paired control and treated values from that extraction; horizontal bars are group means. Molybdenum was determined by the quercetin–molybdate colorimetric assay and read from the molybdate standard curve (Fig. S2); values are apparent concentrations and lie above the highest molybdate standard, so they are extrapolated (Fig. S3, Fig. S4). Data were analyzed with a linear mixed-effects model with culture, treatment and their interaction as fixed effects and EPS extraction as a random effect, fitted by REML, with Type III ANOVA using Satterthwaite degrees of freedom. Molybdate exposure raised EPS-associated molybdenum from 0.0350 to 0.1483 mM in *D. escambiense* (4.24-fold) and from 0.0383 to 0.1695 mM in the enrichment community (4.43-fold); the effect of treatment was significant (F₁,₆ = 143.26, *P* = 2.1 × 10⁻⁵), whereas neither culture type (F₁,₆ = 0.73, *P* = 0.424) nor the culture × treatment interaction (F₁,₆ = 0.78, *P* = 0.412) was. Asterisks denote Holm-adjusted pairwise comparisons of control versus molybdate within each culture: ***, *P* ≤ 0.001 (*D. escambiense P* = 2.3 × 10⁻⁴; enrichment *P* = 2.0 × 10⁻⁴).

## Discussion

Molybdate amendment reduced biofilm biomass in both the *D. escambiense* pure culture and the enrichment community, by 34.7% and 36.1%, respectively, at 0.1 mM. At the environmentally relevant concentration (1.564 µM), only D. escambiense showed a significant reduction (15.7%), although the culture × molybdate interaction was not significant. Despite these reductions, the biofilm-associated fraction of *D. escambiense* exhibited the largest estimated increase in molybdenum concentration (∼129%) though it was not significant after correction. Neither the overall treatment effect (*P* = 0.217) nor the treatment × fraction interaction (*P* = 0.138) was significant in *D. escambiense*, so this pattern is at most consistent with biofilms being a site of molybdenum accumulation in *D. escambiense* monocultures. In the enrichment community, the biofilm-associated fraction showed a stronger response, with the largest estimated increase (∼372%; Holm-adjusted *P* = 0.088) and a significant treatment × fraction interaction (*P* = 0.016), indicating that the response to molybdate differed among fractions. In both cultures, treated supernatants contained less than 0.01 mM more molybdenum than controls, indicating that more than 90% of the 0.1 mM molybdate added was removed from solution, consistent with the near-complete removal of dissolved molybdenum previously measured in the enrichment (Malina et al. 2025).

The molybdate-associated increase in molybdenum recovered from the biofilm fractions suggests a potential role of extracellular polymeric substances in molybdenum sequestration; to investigate this, we tested if extracted EPS could retain molybdenum. EPS plays a large role in metal capture through interactions between dissolved metals and functional groups within the extracellular matrix (Gupta and Diwan 2017). Metal biosorption is commonly seen by negatively charged functional groups which facilitate the binding of metal cations (Li and Yu 2014). However, molybdenum in the environment exists as a negatively charged oxyanion (MoO_4_^2−^), making its interaction with EPS less straightforward. In this study, molybdenum remained in the EPS fraction, following repeated washes, indicating potential binding of Mo. This retention may involve interactions with positively charged functional groups or proteins. Arsenate (AsO_4_^3−^), the polyatomic ion of arsenic commonly found in the environment, has been shown to associate with EPS of *Rhizobium radiobacter* VBCK1062 (Deepika et al. 2016). Because both arsenate and molybdate are negatively charged at neutral pH, direct electrostatic attraction is unlikely. Molybdate may nonetheless associate with EPS directly, through surface complexation with functional groups such as amino and hydroxyl groups. In purified cyanobacterial EPS, it was seen through infrared spectroscopy that arsenic could bind to carbonyl, amino, and hydroxyl groups (Naveed et al. 2020). Cation-mediated bridging, in which multivalent cations link anionic EPS functional groups to oxyanions, has also been proposed. Direct spectroscopic evidence for such ternary complexes exists for arsenate bound to Fe(III)-humic substance complexes at neutral pH, where the bridging Fe(III) occurs as oligomeric clusters rather than as single ions (Mikutta and Kretzschmar 2011). However, in iron-rich organic flocs in a matrix with microbial EPS it was observed that arsenic sorbed entirely to Fe(III)-(oxyhydr)oxides, with no detectable ternary As-Fe(III)-organic matter complexes (ThomasArrigo et al. 2014). Which of these routes, if any, applies to molybdate under sulfidogenic conditions remains to be determined.

To identify genes potentially involved in biofilm development and growth in *D. escambiense,* differential expression analysis was performed on the molybdate-free controls of the biofilm and planktonic cells. Among the genes showing significantly higher expression in biofilm cells, were G394_RS0113645 (log_2_FC = 3.26, *P*_adj_ = 0.010), G394_RS20890 (log_2_FC = 3.98, *P*_adj_ = 0.002), and G394_RS20850 (log_2_FC = 3.19, *P*_adj_ = 0.011). G394_RS0113645, annotated as a PilZ domain-containing protein, exhibited higher expression in biofilm cells compared to planktonic cells under molybdate free conditions. PilZ proteins function as receptors for the bacterial second messenger cyclic di-GMP (c-di-GMP), a regulator of biofilm formation, extracellular polysaccharide production and the transition between planktonic and biofilm lifestyles (Valentini and Filloux 2016; Rodesney et al. 2017; Caly et al. 2015). G394_RS20890 and G394_RS20850, annotated as glycosyltransferase family proteins, were also upregulated in biofilm cells compared to planktonic in molybdate-free conditions. Glycosyltransferases are enzymes responsible for transferring sugars to build complex macromolecules, and have also been connected to biofilm development, as they also synthesize components of EPS and are often seen upregulated in biofilm states across bacterial species (Wang et al. 2026; Dale et al. 2015). Under 0.1 mM molybdate amendment, a second PilZ domain-containing gene, G394_RS0114645, showed significantly lower expression in biofilm cells (log_2_FC = −3.97; *P*_adj_ = 0.043). Although the specific function of this gene in *D. escambiense* is unknown, its reduced expression is consistent with altered c-di-GMP signaling contributing to decreased biofilm formation.

G394_RS0104630, annotated as encoding an N-acyl homoserine lactonase-family protein, was significantly upregulated in molybdate-treated biofilms (log_2_FC = 3.54, *P*_adj_ = 3.2 × 10⁻⁴). AHL lactonases can hydrolyze acyl-homoserine lactone signaling molecules and thereby interfere with AHL-mediated quorum sensing (Wang et al. 2004; Czajkowski and Jafra 2009). Increased expression of this putative lactonase-family gene therefore raises the possibility that molybdate exposure alters quorum-sensing-related processes in biofilm-associated cells. However, its enzymatic activity, substrate specificity, and contribution to biofilm formation in *D. escambiense* remain to be determined.

In the *D. escambiense* monoculture, *modA* (G394_RS0101145) was significantly downregulated following molybdate exposure both across all samples (log₂FC = −3.18, *P*_adj_ = 7.6 × 10⁻³) and within biofilm-associated cells specifically (log₂FC = −3.13, *P*_adj_ = 6.1 × 10⁻³). The *modA* gene encodes the molybdate ABC transporter substrate-binding protein. We previously observed a similar response in the molybdate-amended enrichment community (Malina et al. 2025). ModA is the periplasmic substrate-binding component of the high-affinity ModABC molybdate-transport system, which supplies molybdenum for molybdoenzyme biosynthesis (Self et al. 2001). Downregulation *of modA* is consistent with reduced expression of the high-affinity molybdate-import system under molybdate-replete conditions and may represent a regulatory response that limits intracellular molybdate uptake. This response also suggests that the elevated molybdenum recovered from the biofilm-associated fraction is unlikely to result solely from increased canonical ModABC-mediated import. Instead, cellular uptake, cell-surface association, extracellular polymeric-substance binding, and extracellular precipitation may each contribute to the molybdenum associated with this fraction.

Biofilm-associated cells exhibited a larger number of molybdate-responsive genes than planktonic cells. Differential expression analysis identified 35 genes differentially regulated under biofilm conditions and 6 in planktonic cells when exposed to molybdate. However, the growth mode × molybdate interaction was not detected for any individual gene, and with two biological replicates per group, power to detect one was limited; this difference is therefore not statistically supported. Previous TEM microscopy identified intracellular accumulation of precipitates in *D. escambiense* after molybdate treatment (Malina et al. 2025). Although intracellular accumulation likely contributes to molybdenum sequestration, the retention of molybdenum by extracted EPS suggests that multiple mechanisms, including adsorption to extracellular polymeric substances may contribute to the molybdenum recovered from the biofilm-associated fraction, although the current assay does not distinguish extracellular adsorption from cellular uptake or precipitation.

A group of genes showed particularly high expression in molybdate-amended biofilms relative to untreated biofilms and planktonic cells. This group included genes annotated as encoding a NifB/NifX-family metal-cluster-binding protein, an iron-sulfur cluster assembly scaffold protein, a putative periplasmic heavy-metal sensor, an Mrp/NBP35-family ATP-binding protein, a putative N-acyl homoserine lactonase-family protein, and an MBL-fold metallo-hydrolase. Their coordinated expression is consistent with a biofilm-associated response involving metal homeostasis, cofactor assembly, cellular signaling, and stress adaptation. G394_RS20130, annotated as encoding a putative periplasmic heavy-metal sensor, may participate in detecting or responding to changes in the extracellular chemical environment. The periplasmic metal-sensing protein CnrX has been associated with metal resistance and the response to lead and cadmium in *Burkholderia zhejiangensis* (Hernández-Guerrero et al. 2025). This comparison provides a possible functional precedent for the involvement of periplasmic sensory proteins in bacterial metal responses. G394_RS0104625, annotated as encoding an MBL-fold metallo-hydrolase, was also upregulated in molybdate-treated biofilms. A member of this broad protein family has previously been associated with arsenic-stress resistance in *Sulfobacillus thermotolerans* (Panyushkina et al. 2020), suggesting that MBL-fold metallo-hydrolases may participate in cellular responses to metal or metalloid stress in some organisms. These genes define a candidate biofilm-associated response to molybdate exposure involving metal-responsive signaling, cofactor assembly, and stress adaptation. While comparisons with other organisms provide plausible functional precedents, functional studies will be required to determine whether these genes contribute directly to molybdate detection, tolerance, accumulation, or biofilm regulation.

This study provides insight into the physiological and transcriptional responses of *D. escambiense* to molybdenum exposure and identifies biofilms as potential contributors to molybdenum sequestration, with a fraction-dependent response in the enrichment community supported by a significant treatment × fraction interaction. Despite reductions in biofilm biomass in response to molybdenum, the biofilm-associated fraction exhibited the largest estimated increase in recovered molybdenum following molybdate exposure. The retention of molybdenum by EPS extracts further supports a potential role for the extracellular matrix in molybdenum immobilization. Transcriptomics showed distinct responses associated with biofilm growth and molybdenum exposure, indicating that biofilm cells show a distinct physiological response to molybdenum exposure. Together, these findings suggest an importance of extracellular retention and microbial physiological responses in the fate of molybdenum in the environment. Molybdenum was quantified colorimetrically rather than by elemental analysis, and the assay response is enhanced in the presence of extracellular polymeric substances. Reported concentrations are therefore apparent values suited to within-fraction comparison, and the absolute extent of molybdenum accumulation needs to be further analyzed by elemental quantification. Further work is also needed to identify specific mechanisms governing molybdenum binding by EPS and may inform the development of both in situ and *ex situ* bioremediation strategies.

## Data availability

Raw sequence data for all twelve libraries have been deposited in the NCBI Sequence Read Archive under BioProject PRJNA1579088. Differential expression results, including the gene lists underlying Figure 3, are provided in Dataset S1. Source data and statistics for Figures 1, 2, 4 and 5 are provided in Dataset S2.

## Acknowledgements

This work was funded by the Electric Power Research Institute (EPRI) Groundwater Resource Center.

## Author Contributions

M.R., A.S.O., R.T.: Designed research; M.R.: performed research; M.R., R.T.: contributed analytics tools; A.S.O., R.T., contributed reagents; M.R., A.S.O., R.T.: analyzed data; M.R., A.S.O., R.T.: wrote and edited the paper.

## References

Agency for Toxic Substances and Disease Registry (ATSDR). 2020. Toxicological Profile for Molybdenum. Agency for Toxic Substances and Disease Registry, US Department of Health and Human Services, Atlanta, GA.

Allkja J, van Charante F, Aizawa J, Reigada I, Guarch-Pérez C, Vazquez-Rodriguez JA, Cos P, Coenye T, Fallarero A, Zaat SAJ, Felici A, Ferrari L, Azevedo NF, Parker AE, Goeres DM. 2021. Interlaboratory study for the evaluation of three microtiter plate-based biofilm quantification methods. Sci Rep 11:13779.

Booth SC, Workentine ML, Wen J, Shaykhutdinov R, Vogel HJ, Ceri H, Turner RJ, Weljie AM. 2011. Differences in Metabolism between the Biofilm and Planktonic Response to Metal Stress. J Proteome Res 10:3190–3199.

Caly DL, Bellini D, Walsh MA, Dow JM, Ryan RP. 2015. Targeting Cyclic di-GMP Signalling: A Strategy to Control Biofilm Formation? Current Pharmaceutical Design 21:12–24.

Czajkowski R, Jafra S. 2009. Quenching of acyl-homoserine lactone-dependent quorum sensing by enzymatic disruption of signal molecules. Acta Biochim Pol 56:1–16.

Dale JL, Cagnazzo J, Phan CQ, Barnes AMT, Dunny GM. 2015. Multiple Roles for Enterococcus faecalis Glycosyltransferases in Biofilm-Associated Antibiotic Resistance, Cell Envelope Integrity, and Conjugative Transfer. Antimicrob Agents Chemother 59:4094–4105.

Deepika KV, Raghuram M, Kariali E, Bramhachari PV. 2016. Biological responses of symbiotic Rhizobium radiobacter strain VBCK1062 to the arsenic contaminated rhizosphere soils of mung bean. Ecotoxicology and Environmental Safety 134:1–10.

Donaghy AP, Schut GJ, Shao N, Poole FL, Adams MWW. 2025. Colorimetric Determination of Tungsten and Molybdenum in Biological Samples. Bio Protoc 15:e5195.

Feng P, Xiang Y, Cao D, Li H, Wang L, Wang M, Jiang T, Wang Y, Wang D, Shen H. 2022. Occurrence of methylmercury in aerobic environments: Evidence of mercury bacterial methylation based on simulation experiments. Journal of Hazardous Materials 438:129560.

Filloux A, Ramos JL (eds). 2014. Pseudomonas: Methods and Protocols. Methods Mol Biol 1149. Humana Press, New York, NY.

Gadd GM, White C. 1993. Microbial treatment of metal pollution — a working biotechnology? Trends in Biotechnology 11:353–359.

Genthner BRS, Friedman SD, Devereux R. 1997. Reclassification of Desulfovibrio desulfuricans Norway 4 as Desulfomicrobium norvegicum comb. nov. and Confirmation of Desulfomicrobium escambiense (corrig., Formerly “escambium”) as a New Species in the Genus Desulfomicrobium. International Journal of Systematic and Evolutionary Microbiology 47:889–892.

Goldberg S, Forster HS, Godfrey CL. 1996. Molybdenum adsorption on oxides, clay minerals, and soils. Soil Sci Soc Am J 60:425–432.

Gupta P, Diwan B. 2017. Bacterial Exopolysaccharide mediated heavy metal removal: A Review on biosynthesis, mechanism and remediation strategies. Biotechnol Rep (Amst) 13:58–71.

Gustafsson JP. 2003. Modelling molybdate and tungstate adsorption to ferrihydrite. Chemical Geology 200:105–115.

Hall-Stoodley L, Costerton JW, Stoodley P. 2004. Bacterial biofilms: from the Natural environment to infectious diseases. Nat Rev Microbiol 2:95–108.

Han J, Zou J, Xu G, Liu X, Jiang L, Yang H, Zhu G, Bai J, Guo Y, Wang P, Luan L, Dou J. 2026. Uranium adsorption by extracellular polymeric substances from Desulfovibrio vulgaris UR1: extraction optimization and binding mechanisms. J Hazard Mater 508:141917.

Harkness JS, Darrah TH, Moore MT, Whyte CJ, Mathewson PD, Cook T, Vengosh A. 2017. Naturally Occurring versus Anthropogenic Sources of Elevated Molybdenum in Groundwater: Evidence for Geogenic Contamination from Southeast Wisconsin, United States. Environ Sci Technol 51:12190–12199.

Hernández-Guerrero AA, Castrejón-Godínez ML, Mussali-Galante P, Tovar-Sánchez E, Rodríguez A. 2025. In Vitro Removal of Cd and Pb Through the Bacterial Strain Burkholderia zhejiangensis CEIB S4-3: Efficiency and Cellular Mechanisms Implicated in the Process. Processes 13:276.

Hu C, Yang Z, Chen Y, Tang J, Zeng L, Peng C, Chen L, Wang J. 2024. Unlocking soil revival: the role of sulfate-reducing bacteria in mitigating heavy metal contamination. Environ Geochem Health 46:417.

Jasu A, Ray RR. 2021. Biofilm mediated strategies to mitigate heavy metal pollution: A critical review in metal bioremediation. Biocatalysis and Agricultural Biotechnology 37:102183.

Kuznetsova A, Brockhoff PB, Christensen RHB. 2017. lmerTest Package: Tests in Linear Mixed Effects Models. Journal of Statistical Software 82:1–26.

Lenth RV, Piaskowski J, Banfai B, Bolker B, Buerkner P, Giné-Vázquez I, Hervé M, Jung M, Love J, Miguez F, Riebl H, Singmann H, Derumigny A, Schmidt P, Brooks W. 2026. emmeans: Estimated Marginal Means, aka Least-Squares Means (2.0.5).

Li W-W, Yu H-Q. 2014. Insight into the roles of microbial extracellular polymer substances in metal biosorption. Bioresource Technology 160:15–23.

Love MI, Huber W, Anders S. 2014. Moderated estimation of fold change and dispersion for RNA-seq data with DESeq2. Genome Biol 15:550.

Malina N, Tollerson R, Monami SJ, Rivera E, Lee M-K, Bilenker LD, Ojeda AS. 2025. Microbial community diversity and geochemistry inform bioremediation of molybdenum-contaminated groundwater. Appl Environ Microbiol 91:e0098825.

Mikutta C, Kretzschmar R. 2011. Spectroscopic evidence for ternary complex formation between arsenate and ferric iron complexes of humic substances. Environ Sci Technol 45:9550–9557.

Naveed S, Li C, Zhang J, Zhang C, Ge Y. 2020. Sorption and transformation of arsenic by extracellular polymeric substances extracted from Synechocystis sp. PCC6803. Ecotoxicol Environ Saf 206:111200.

Panyushkina A, Matyushkina D, Pobeguts O. 2020. Understanding Stress Response to High-Arsenic Gold-Bearing Sulfide Concentrate in Extremely Metal-Resistant Acidophile Sulfobacillus thermotolerans. Microorganisms 8:1076.

Pichler T, Renshaw CE, Sültenfuß J. 2017. Geogenic As and Mo groundwater contamination caused by an abundance of domestic supply wells. Appl Geochem 77:68–79.

Pinheiro JC, Bates DM. 2000. Mixed-Effects Models in S and S-PLUS. Springer, New York, NY.

Postgate JR. 1963. Versatile medium for the enumeration of sulfate-reducing bacteria. Appl Microbiol 11:265–267.

Resch A, Rosenstein R, Nerz C, Götz F. 2005. Differential Gene Expression Profiling of Staphylococcus aureus Cultivated under Biofilm and Planktonic Conditions. Applied and Environmental Microbiology 71:2663–2676.

Rodesney CA, Roman B, Dhamani N, Cooley BJ, Katira P, Touhami A, Gordon VD. 2017. Mechanosensing of shear by Pseudomonas aeruginosa leads to increased levels of the cyclic-di-GMP signal initiating biofilm development. Proceedings of the National Academy of Sciences 114:5906–5911.

Self WT, Grunden AM, Hasona A, Shanmugam KT. 2001. Molybdate transport. Research in Microbiology 152:311–321.

Tayang A, Songachan LS. 2021. Microbial Bioremediation of Heavy Metals. Current Science 120:1013.

ThomasArrigo LK, Mikutta C, Byrne J, Barmettler K, Kappler A, Kretzschmar R. 2014. Iron and arsenic speciation and distribution in organic flocs from streambeds of an arsenic-enriched peatland. Environ Sci Technol 48:13218–13228.

Thorgersen MP, Lancaster WA, Vaccaro BJ, Poole FL, Rocha AM, Mehlhorn T, Pettenato A, Ray J, Waters RJ, Melnyk RA, Chakraborty R, Hazen TC, Deutschbauer AM, Arkin AP, Adams MWW. 2015. Molybdenum Availability Is Key to Nitrate Removal in Contaminated Groundwater Environments. Appl Environ Microbiol 81:4976–4983.

Valentini M, Filloux A. 2016. Biofilms and Cyclic di-GMP (c-di-GMP) Signaling: Lessons from Pseudomonas aeruginosa and Other Bacteria. J Biol Chem 291:12547–12555.

Wang H, Fan Q, Liu B, Wang Y, Jia A, Yi L, Wang Y. 2026. Glycosyltransferases play a pivotal role in regulating biofilm formation and pathogenicity in Streptococcus suis. Veterinary Microbiology 315:110962.

Wang L, Liu H, Wang F, Wang Y, Xiang Y, Chen Y, Wang J, Wang D, Shen H. 2024. The different effects of molybdate on Hg(II) bio-methylation in aerobic and anaerobic bacteria. Front Microbiol 15:1376844.

Wang L-H, Weng L-X, Dong Y-H, Zhang L-H. 2004. Specificity and enzyme kinetics of the quorum quenching N-Acyl homoserine lactone lactonase (AHL-lactonase). J Biol Chem 279:13645–13651.

Xu Y-N, Chen Y. 2020. Advances in heavy metal removal by sulfate-reducing bacteria. Water Sci Technol 81:1797–1827.

Zhou X, He T, Yin Y, Jiang T, Wu P, Liu J, Wang Y, Yin D, Liu E, Ma S, Xie Q. 2025. Elevated methylmercury production in seasonally inundated sediments: Insights from DOM molecular composition. Journal of Hazardous Materials 487:137095.

