## Supplemental Figures for "Extracellular polymeric substances retain molybdenum in sulfate-reducing biofilms of *Desulfomicrobium escambiense* and a groundwater SRB enrichment culture"

Supplement

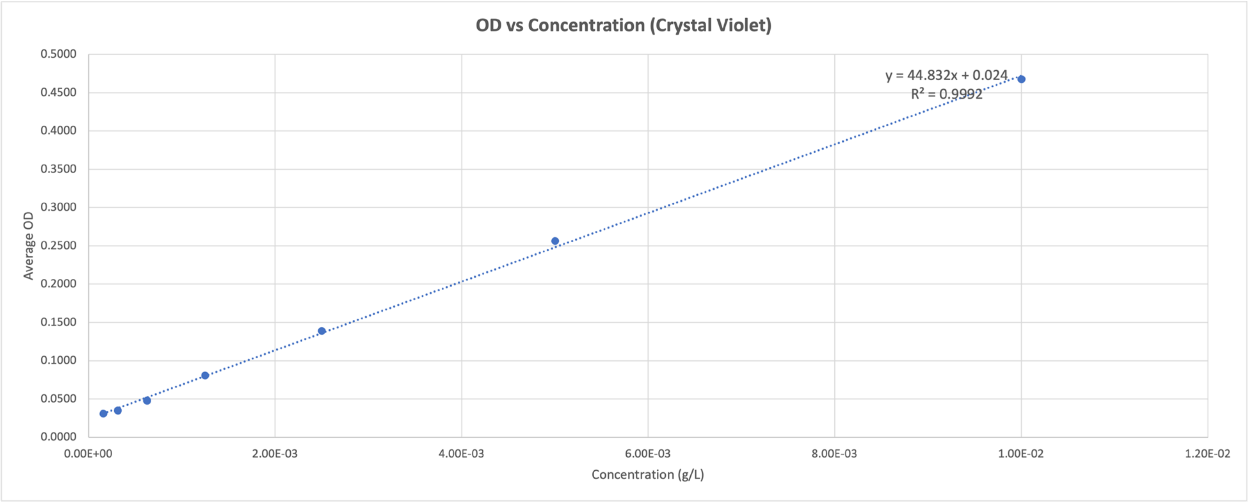


**Figure S1 Crystal Violet Biofilm Assay Standard Curve.** A standard curve was generated by serially diluting 0.001% crystal violet across a 96-well plate. Percent crystal violet was transformed into g/L and $A_{540}$ values were averaged across replicated and plotted against each other. Linear regression analysis was performed, resulting in the equation used to transform absorbance data into a concentration value.

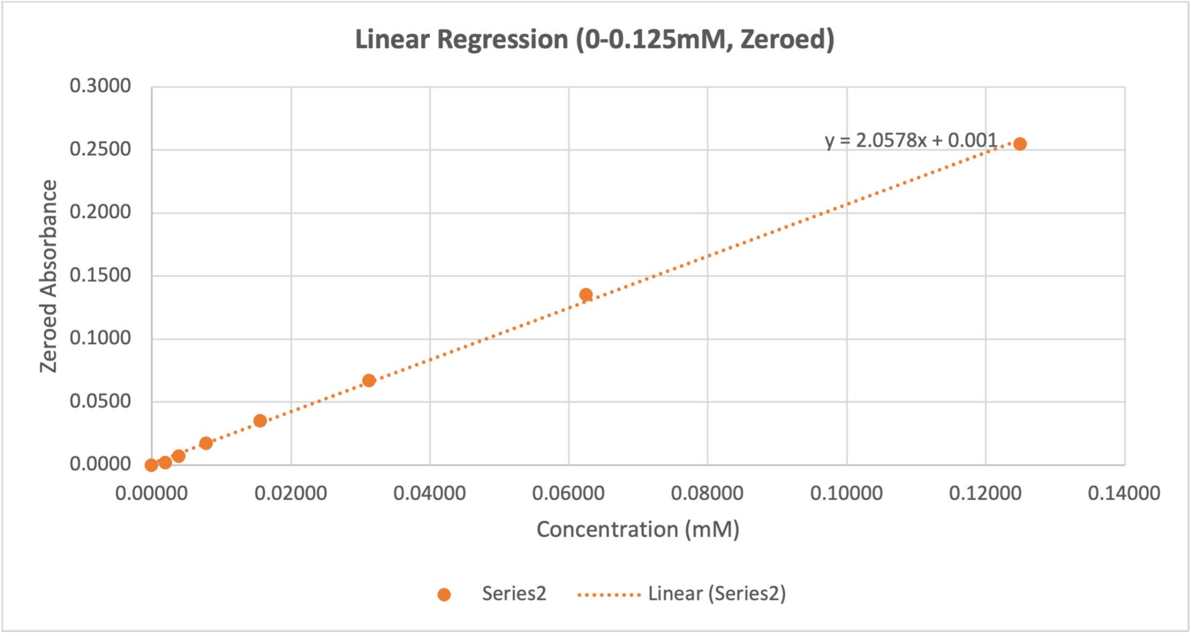


**Figure S2 Molybdenum Colorimetric Assay Standard Curve .** A standard curve was generated using Molybdate concentrations of 0 mM to 0.125 mM. The standard assay was performed following the protocol described and analyzed on a 96-well plate spectrophotometer with absorbance measured at 419 nm.

**Table S1.** Statistical analysis of crystal violet biofilm biomass between culture types and molybdate treatments.

| Culture | Effect or comparison | num df | den df | F | Mean difference (g/L) | Reduction (%) | P |
|---|---|---|---|---|---|---|---|
| **A. Type III ANOVA** | | | | | | | |
| — | Culture type | 1 | 4 | 4.90 | — | — | 0.0912 |
| — | Molybdate concentration | 2 | 8 | 42.95 | — | — | $5.27 \times 10^{-5}$ |
| — | Culture × Molybdate concentration | 2 | 8 | 1.63 | — | — | 0.255 |
| **B. Within-culture treatment comparisons** | | | | | | | |
| D. escambiense | 1.564 µM vs. 0 mM | — | — | — | -0.002918 | 15.7 | 0.0152 |
| D. escambiense | 0.1 mM vs. 0 mM | — | — | — | -0.006437 | 34.7 | $4.20 \times 10^{-4}$ |
| D. escambiense | 0.1 mM vs. 1.564 µM | — | — | — | -0.003519 | 22.5 | 0.0119 |
| Enrichment | 1.564 µM vs. 0 mM | — | — | — | -0.000538 | 3.4 | 0.587 |
| Enrichment | 0.1 mM vs. 0 mM | — | — | — | -0.005637 | 36.1 | 0.00104 |
| Enrichment | 0.1 mM vs. 1.564 µM | — | — | — | -0.005100 | 33.8 | 0.00133 |
| **C. Between-culture comparisons** | | | | | | | |
| — | 0 mM | — | — | — | 0.002934 | — | 0.0856 |
| — | 1.564 µM | — | — | — | 0.000553 | — | 0.640 |
| — | 0.1 mM | — | — | — | 0.002134 | — | 0.185 |
| **D. Comparisons against uninoculated control** | | | | | | | |
| D. escambiense | 0 mM vs. abiotic control | — | — | — | 0.017634 | — | $2.59 \times 10^{-9}$ |
| D. escambiense | 1.564 µM vs. abiotic control | — | — | — | 0.014715 | — | $1.96 \times 10^{-8}$ |
| D. escambiense | 0.1 mM vs. abiotic control | — | — | — | 0.011197 | — | $2.00 \times 10^{-7}$ |
| Enrichment | 0 mM vs. abiotic control | — | — | — | 0.014700 | — | $1.96 \times 10^{-8}$ |
| Enrichment | 1.564 µM vs. abiotic control | — | — | — | 0.014162 | — | $1.96 \times 10^{-8}$ |
| Enrichment | 0.1 mM vs. abiotic control | — | — | — | 0.009062 | — | $1.10 \times 10^{-6}$ |

*Linear mixed-effects models were fit with biological replicate as a random effect. Type III ANOVA used Satterthwaite's approximation for degrees of freedom, and pairwise comparisons used estimated marginal means with Holm-adjusted P values. Mean differences are in g/L and represent the first group in the comparison minus the second; between-culture differences are D. escambiense minus enrichment. Percentage reductions are relative to the reference treatment within each culture.*

**Table S2.** Marginal F-tests from the linear mixed-effects models of apparent molybdenum concentration.

| Culture | Effect | num df | den df | F | P |
| --- | --- | --- | --- | --- | --- |
| D. escambiense | (Intercept) | 1 | 10 | 84.30 | $3.46 \times 10^{-6}$ |
| D. escambiense | Treatment | 1 | 5 | 1.99 | 0.217 |
| D. escambiense | Fraction | 2 | 10 | 10.19 | 0.00386 |
| D. escambiense | Treatment × Fraction | 2 | 10 | 2.44 | 0.138 |
| Enrichment | (Intercept) | 1 | 10 | 90.50 | $2.51 \times 10^{-6}$ |
| Enrichment | Treatment | 1 | 5 | 0.99 | 0.364 |
| Enrichment | Fraction | 2 | 10 | 2.28 | 0.153 |
| Enrichment | Treatment × Fraction | 2 | 10 | 6.49 | 0.0156 |

*Models were fitted separately for each culture type by restricted maximum likelihood with biological replicate (culture bottle) as a random effect and a power-of-the-fitted-value variance function. Degrees of freedom are containment degrees of freedom.*

**Table S3.** Estimated marginal mean apparent molybdenum concentrations by treatment and fraction.

| Culture | Treatment | Fraction | Mean (mM) | SE | df | Lower 95% CI | Upper 95% CI |
|---|---|---|---|---|---|---|---|
| D. escambiense | Control | Supernatant | 0.0194 | 0.0021 | 6 | 0.0143 | 0.0246 |
| D. escambiense | 0.1 mM Mo | Supernatant | 0.0236 | 0.0021 | 5 | 0.0183 | 0.0290 |
| D. escambiense | Control | Planktonic | 0.0299 | 0.0033 | 6 | 0.0218 | 0.0381 |
| D. escambiense | 0.1 mM Mo | Planktonic | 0.0419 | 0.0062 | 5 | 0.0259 | 0.0578 |
| D. escambiense | Control | Biofilm | 0.0241 | 0.0024 | 6 | 0.0181 | 0.0300 |
| D. escambiense | 0.1 mM Mo | Biofilm | 0.0551 | 0.0141 | 5 | 0.0188 | 0.0914 |
| Enrichment | Control | Supernatant | 0.0188 | 0.0020 | 6 | 0.0140 | 0.0236 |
| Enrichment | 0.1 mM Mo | Supernatant | 0.0217 | 0.0022 | 5 | 0.0162 | 0.0273 |
| Enrichment | Control | Planktonic | 0.0279 | 0.0038 | 6 | 0.0187 | 0.0371 |
| Enrichment | 0.1 mM Mo | Planktonic | 0.0557 | 0.0101 | 5 | 0.0298 | 0.0816 |
| Enrichment | Control | Biofilm | 0.0208 | 0.0023 | 6 | 0.0151 | 0.0266 |
| Enrichment | 0.1 mM Mo | Biofilm | 0.0982 | 0.0255 | 5 | 0.0328 | 0.1636 |

*Values are apparent concentrations in mM, read from the molybdate standard curve. The assay response is enhanced in the presence of extracellular polymeric substances, so concentrations are compared between treatments within a fraction and not between fractions. CI, confidence interval.*

**Table S4.** Treatment comparisons within each fraction.

| Culture | Fraction | Contrast | Difference (mM) | SE | df | t | P | P (Holm) |
|---|---|---|---|---|---|---|---|---|
| D. escambiense | Supernatant | 0.1 mM Mo - Control | 0.0042 | 0.0030 | 5 | 1.41 | 0.217 | 0.303 |
| D. escambiense | Planktonic | 0.1 mM Mo - Control | 0.0119 | 0.0071 | 5 | 1.69 | 0.151 | 0.303 |
| D. escambiense | Biofilm | 0.1 mM Mo - Control | 0.0310 | 0.0143 | 5 | 2.16 | 0.0829 | 0.249 |
| Enrichment | Supernatant | 0.1 mM Mo - Control | 0.0029 | 0.0029 | 5 | 1.00 | 0.364 | 0.364 |
| Enrichment | Planktonic | 0.1 mM Mo - Control | 0.0278 | 0.0108 | 5 | 2.59 | 0.0491 | 0.0981 |
| Enrichment | Biofilm | 0.1 mM Mo - Control | 0.0774 | 0.0256 | 5 | 3.03 | 0.0292 | 0.0876 |

*Differences are molybdate-treated minus control, in mM. P values were adjusted by the Holm method across the three fractions within each culture type. Confidence intervals are unadjusted.*

**Table S5.** Interaction contrasts: differences between fractions in the size of the molybdate treatment effect.

| Culture | Treatment contrast | Fraction contrast | Difference (mM) | SE | df | t | P | P (Holm) |
|---|---|---|---|---|---|---|---|---|
| D. escambiense | 0.1 mM Mo - Control | Supernatant - Planktonic | -0.0077 | 0.0066 | 10 | -1.16 | 0.272 | 0.495 |
| D. escambiense | 0.1 mM Mo - Control | Supernatant - Biofilm | -0.0268 | 0.0141 | 10 | -1.89 | 0.0875 | 0.262 |
| D. escambiense | 0.1 mM Mo - Control | Planktonic - Biofilm | -0.0191 | 0.0155 | 10 | -1.23 | 0.248 | 0.495 |
| Enrichment | 0.1 mM Mo - Control | Supernatant - Planktonic | -0.0249 | 0.0112 | 10 | -2.23 | 0.0496 | 0.0992 |
| Enrichment | 0.1 mM Mo - Control | Supernatant - Biofilm | -0.0744 | 0.0257 | 10 | -2.89 | 0.016 | 0.0481 |
| Enrichment | 0.1 mM Mo - Control | Planktonic - Biofilm | -0.0495 | 0.0277 | 10 | -1.79 | 0.104 | 0.104 |

*Each value is a difference of differences, in mM: the treatment effect in the first fraction minus the treatment effect in the second. P values were adjusted by the Holm method across the three contrasts within each culture type. Confidence intervals are Bonferroni-adjusted.*

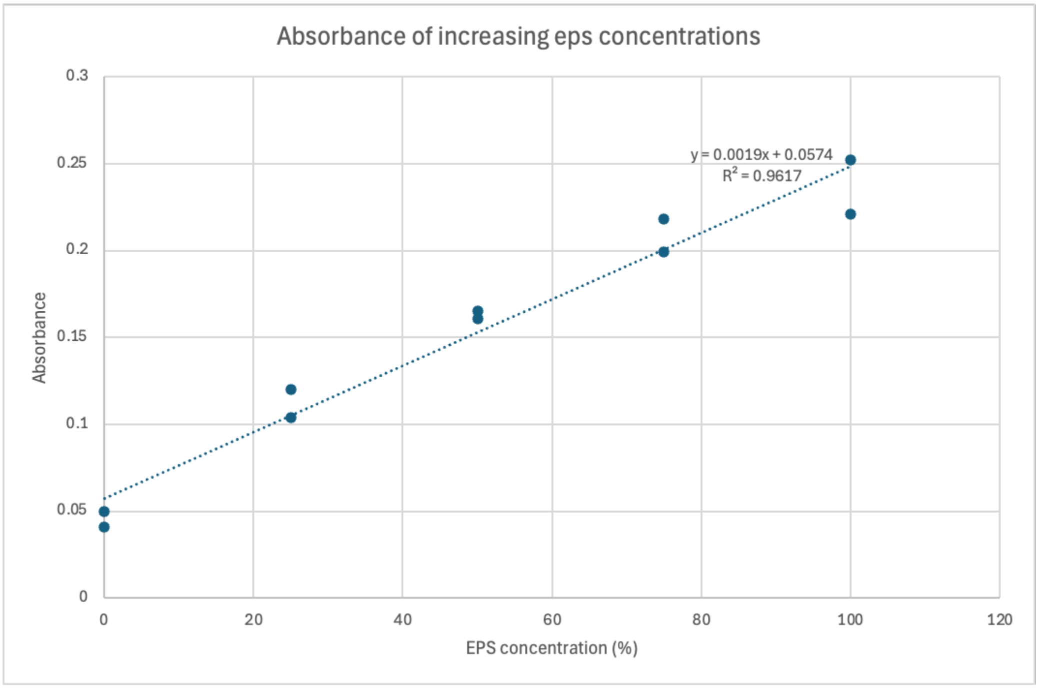


**Figure S3. Linear Relationship of absorbance and EPS concentration.** Increasing volumes of EPS stock solution with no molybdenum were tested in the Quercetic-Molybdenum Colorimetric assay (0 µL, 10 µL, 20 µL, 30 µL, 40 µL).

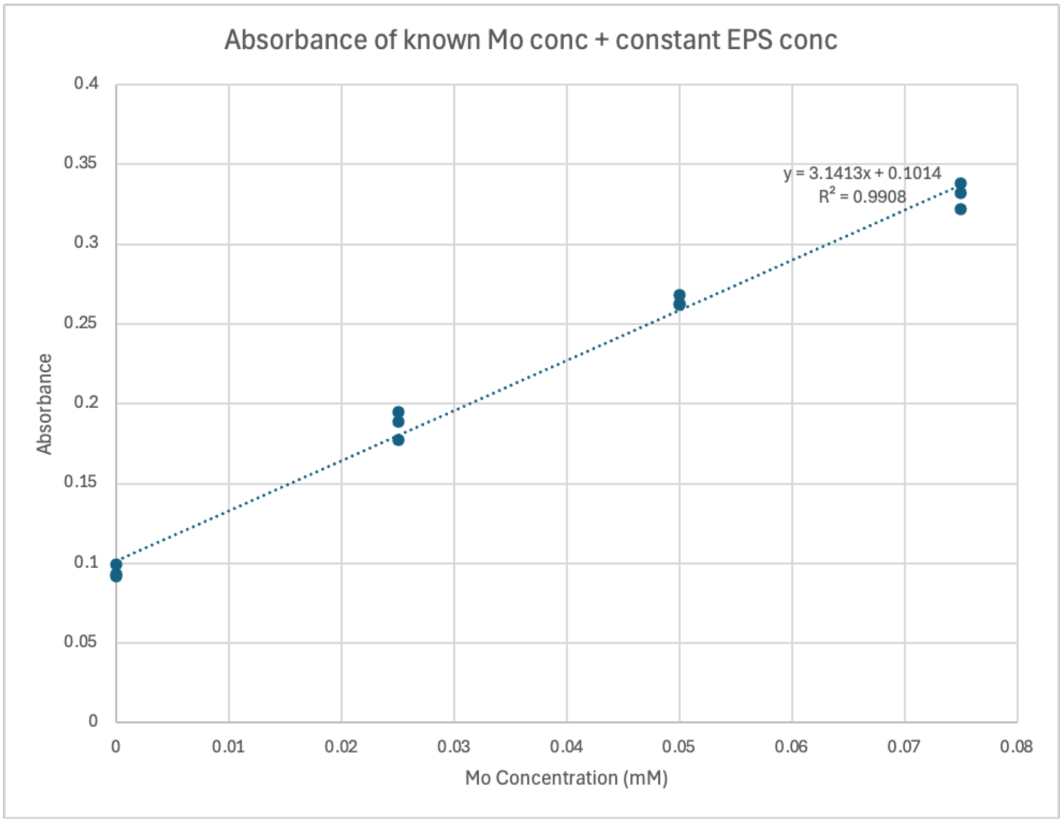


**Figure S4. Increasing molybdenum concentration and constant EPS concentration shows a linear relationship.** To test if molybdenum concentrations were still recoverable with background interference with EPS, a constant volume of EPS was added into known, increasing concentrations of molybdenum.

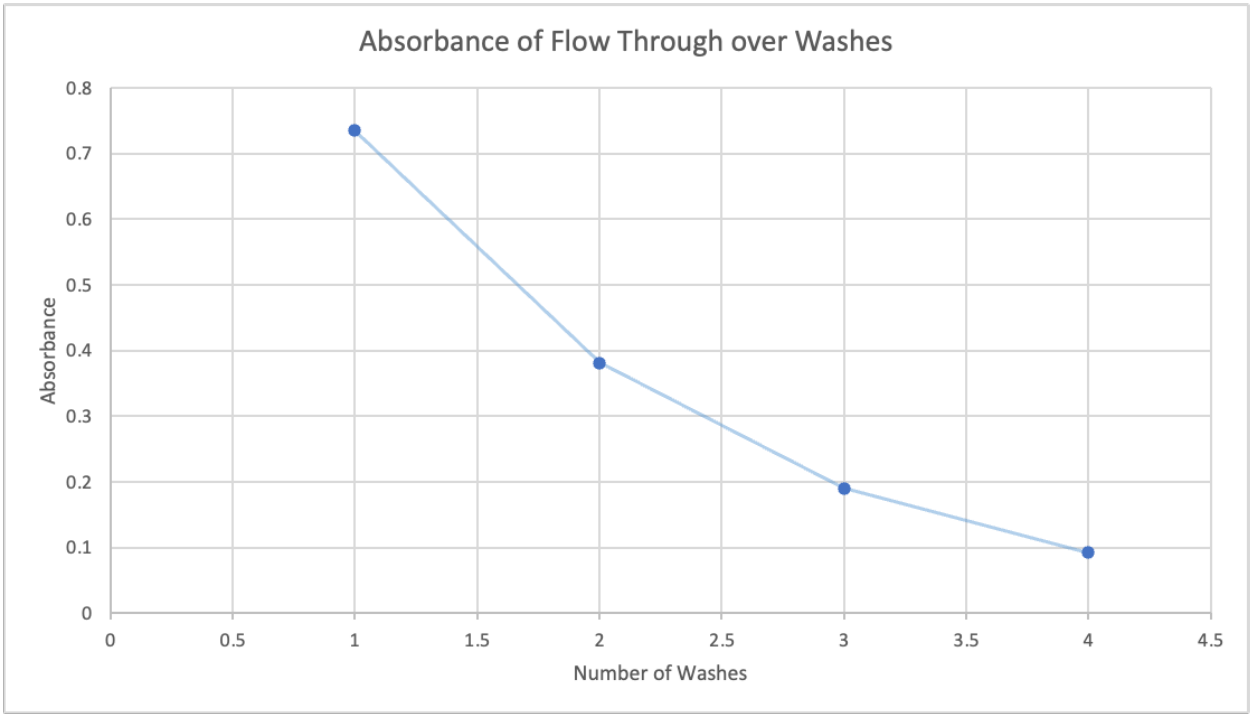


**Figure S5. Decreasing Mo absorbance over washes.**
